# Exploiting the death receptor pathway to overcome intrinsic resistance to CD19 CAR-NK cells in aggressive non-Hodgkin’s lymphoma

**DOI:** 10.64898/2026.12.18.774194

**Authors:** Soumyadipta Kundu, Leonie Durkan, Jacopo U Verga, Caroline A Heckman, Eva Szegezdi, Michael O’Dwyer

## Abstract

Diffuse large cell B cell lymphoma (DLBCL) is an aggressive non-Hodgkin’s lymphoma (NHL). Though most patients are cured with initial chemoimmunotherapy, approximately 30-40% are either primary refractory or relapse following an initial remission. Increasingly, CD19-targeted CAR-T cells are deployed as a second-line treatment for DLBCL, yet 5-year progression free survival is only 30-40%. While antigen loss is a well-recognized cause for relapse, in many cases treatment resistance results from tumour-intrinsic mechanisms, including dysregulated apoptotic signalling through anti-apoptotic Bcl-2 family members and the NF-κB pathway, or through overexpression of SERPINB9, leading to granzyme B resistance.

We hypothesized that engineering natural killer (NK) immune effector cells to overexpress membrane bound (mb)-TRAIL, a natural ligand for the death receptors DR4/DR5, could partly overcome intrinsic resistance by directly engaging death receptors on tumour cells, enabling tumour cell killing in an antigen-independent manner. We further hypothesized that the use of small molecule inhibitors could unlock resistance within the death receptor pathway and partner well with NK cells overexpressing mb-TRAIL.

As allogeneic CD19 CAR-NK cells are a promising, potential off-the-shelf alternative to CD19 CAR-T cells, we evaluated whether mb-TRAIL engineering with small molecule sensitization of tumour cells, could enhance CD19 CAR-NK cell potency against relapsed/refractory NHL, thereby introducing a CAR-independent killing mechanism capable of overcoming resistance to CAR-mediated recognition alone, while also circumventing impaired death receptor signalling mediated resistance. Our results support mb-TRAIL-engineered CD19 CAR-NK cells with small-molecule sensitization as a promising therapeutic strategy to overcome tumour intrinsic resistance and improve outcomes in relapsed/refractory B-cell NHL.

**Key Points:**

- mb-TRAIL-engineered CD19 CAR-NK cells combined with TRAIL-sensitizing agents represent a synergistic and translationally promising strategy for treating aggressive NHL.
- Leveraging the death receptor signalling pathway demonstrates a potential CAR-independent mechanism of targeting aggressive NHLs.

**Visual Abstract:** 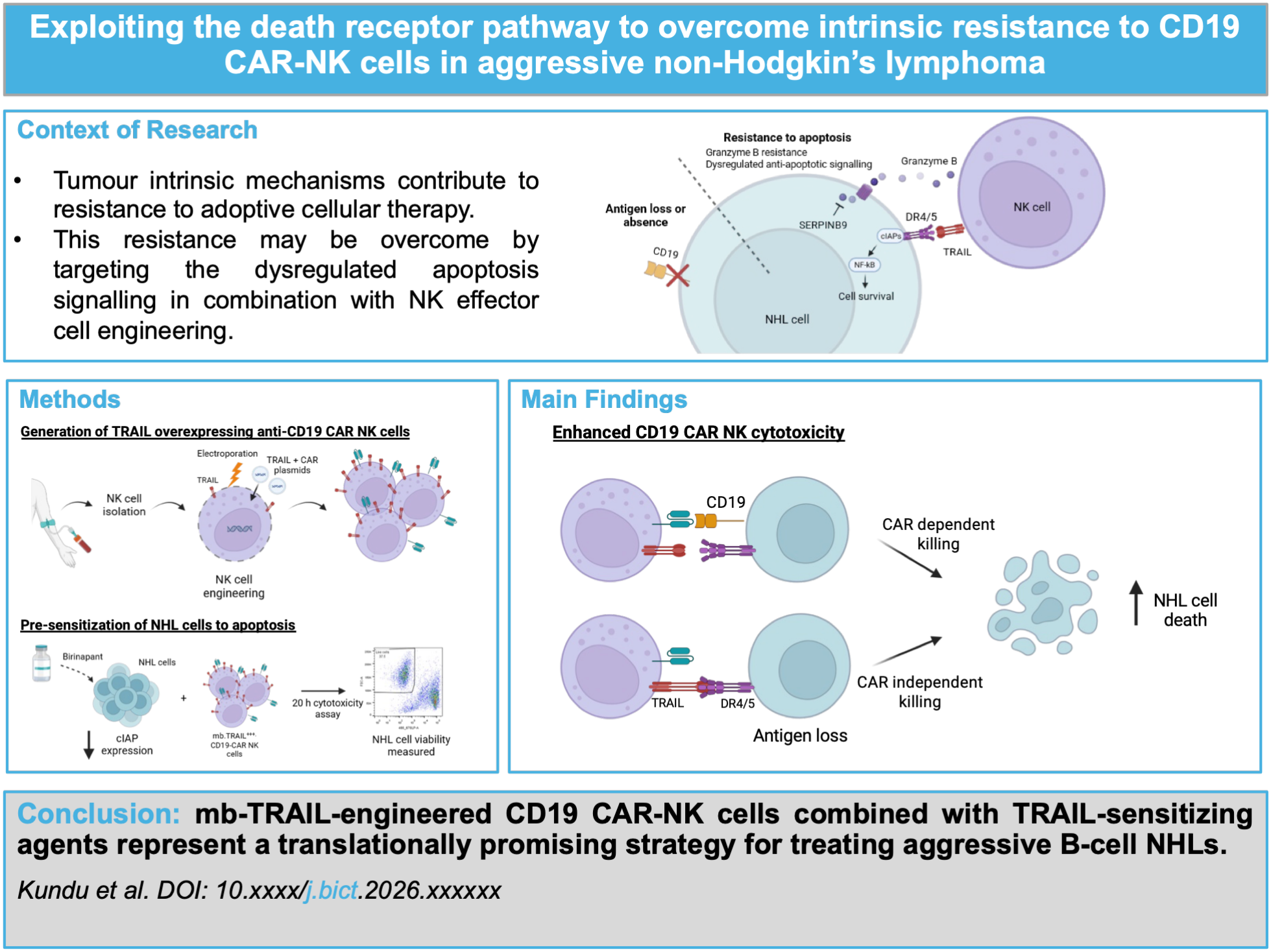

## 3. Introduction

NHLs comprise of a heterogeneous group of haematological malignancies ranging from indolent to highly aggressive subtypes, including diffuse large B-cell lymphoma (DLBCL) and Burkitt lymphoma (BL)[1,2] DLBCL is the most common subtype, accounting for 25-30% of cases and is characterized by aggressive clinical behaviour and variable treatment responses [3]. While frontline treatment with R-CHOP or Pola-R-CHP achieves initial complete remission (CR) in 74-78% of patients with newly diagnosed DLBCL and 5-year progression-free survival in 59-65%, the remaining 35-41% develop primary refractory disease or relapse, predominantly within 2 years of completion of therapy [2,4–6]. Management of relapsed or refractory DLBCL remains challenging. Early relapse (<1 year) occurs in 50-60% of patients and is associated with chemoresistance and poor response to second-line therapies (overall response rate [ORR]: 20-35%; complete remission [CR]: 10-20%) [7–9]. A further 20-30% of patients relapse later (12-24 months) [10–12]. Although these patients demonstrate improved responses to salvage chemotherapy (ORR: 50-70%; CR: 30-40%) and may proceed to autologous stem cell transplantation [13], over one-third ultimately relapse, with post-remission survival remaining limited (7-18 months) [14,15].

Adoptive cell therapies have transformed the treatment landscape of haematological malignancies. In particular, chimeric antigen receptor (CAR) engineering has enabled immune cell therapies to achieve durable responses in otherwise treatment-refractory cancers [16,17]. CD19-directed CAR T-cell therapies have demonstrated remarkable efficacy across B-cell malignancies, including DLBCL, B-cell acute lymphoblastic leukaemia (B-ALL), high-grade B-cell lymphoma, mantle cell lymphoma and follicular lymphoma, leading to regulatory approvals [18]. As second-line therapy, although CD19 CAR-T cells have markedly improved responses in primary refractory or early-relapsing disease (ORR: 83-86%; CR: 65-74%; 2-year event-free survival: ∼41%) [19,20], approximately 60% of patients ultimately relapse, with resistance driven by factors, including CAR T-cell dysfunction, an immunosuppressive tumour microenvironment, and tumour-intrinsic mechanisms such as antigen escape and apoptosis resistance [21–23]. Notably, recent CRISPR/Cas9 screens have identified key components of the extrinsic apoptosis pathway, including FADD and DR5 (TNFRSF10B), as essential mediators of CAR-T cytotoxicity, with their loss conferring resistance in B-cell NHL [24]. Additionally, the broader application of CAR-T therapies is limited by significant toxicities, including cytokine release syndrome, neurotoxicity, and graft-versus-host disease, as well as logistical challenges related to autologous manufacturing. These challenges have prompted researchers to explore alternative immunotherapies beyond autologous T-cells, such as natural killer (NK) cell-based therapies.

NK cells play a central role in tumour immunosurveillance. Unlike T cells, which rely on antigen recognition via the T-cell receptor in the context of major histocompatibility complex (MHC), NK cells detect malignant cells in an antigen-independent, non-MHC-restricted manner through a balance of germline-encoded activating and inhibitory receptors. This enables recognition of a broad range of transformed cells, including those with downregulated MHC expression, thereby limiting antigen escape [25,26]. NK cells also offer several practical advantages over CAR-T cells. They are associated with a lower risk of cytokine release syndrome and neurotoxicity, and are well-suited for allogeneic, “off-the-shelf” therapeutic [27–29]. Although still in early stages of clinical development, NK cell-based therapies have emerged as a promising complement to CAR-T approaches for both haematological malignancies and solid tumours [30–36].

Recent clinical studies of CD19-directed CAR-NK cells have demonstrated encouraging efficacy in relapsed/refractory B-cell NHL, with response rates comparable to CAR-T therapies and evidence of *in vivo* persistence [23,37,38]. In a phase I trial (NCT03056339), cord blood-derived CD19 CAR-NK cells engineered to express IL-15 and an inducible caspase-9 safety switch achieved overall and complete response rates of 73% and 63%, respectively, with persistence up to 12 months[39–41]. Similarly, induced pluripotent stem cell (iPSC)-derived CAR-NK platforms incorporating multiple genetic edits for improved persistence and cytotoxicity have shown promising early clinical activity with favourable safety profiles (NCT05950334). These cells effectively cleared CD19^+^ B cells and outperformed CAR-T cells when combined with rituximab [42]. Additional studies report durable responses, including in patients previously treated with CAR-T therapy, further supporting the therapeutic potential of NK cell-based approaches in B-cell NHL (NCT04245722) [43].

Targeting apoptotic pathways has emerged as a key strategy to selectively eliminate cancer cells. In B-cell NHL, immune evasion is associated with multiple mechanisms, including downregulation of MHC class I, upregulation of inhibitory ligands such as PD-L1, and increased expression of anti-apoptotic proteins, including inhibitor of apoptosis proteins (IAPs), Bcl-2, Bcl-X_L_, Mcl-1, and c-FLIP [44–48]. These observations provide a strong rationale for combining apoptosis-targeting agents with cellular immunotherapies. Such approaches have been shown to modulate the tumour microenvironment, enhance immune effector function, and restore tumour sensitivity to immune-mediated killing [49–55].

This study aimed to investigate whether death receptor signalling could be leveraged to resensitize aggressive B-cell NHL to CD19 CAR-NK cell cytotoxicity. We show that overcoming apoptosis resistance with a small molecule inhibitor, such as the IAP antagonist birinapant, sensitizes DLBCL and BL cells to NK cell killing through suppression of NF-κB pro-survival signalling, with NK cell cytotoxicity driven primarily by tumour necrosis factor-related apoptosis-inducing ligand (TRAIL) and TNF. Building on this, we engineered CD19 CAR-NK cells to constitutively overexpress membrane-bound TRAIL (mb-TRAIL), which further enhanced the CD19 CAR NK potency. Together, these results warrant further evaluation of mb-TRAIL-armed CD19 CAR-NK cells in combination with anti-apoptotic pathway inhibition as a potential off-the-shelf strategy for relapsed/refractory B-NHL, where intrinsic apoptosis resistance limits current therapies.

## 4. Methods

### Ethical approval

Healthy donor-derived peripheral blood samples used for NK isolation were received from the Healthy Donor Clinic of University Hospital Galway from consented donors (Research Ethics Committee approval ref. no: 2021.09.010). Primary DLBCL samples were obtained from Blood Cancer Biobank Ireland (University of Galway) and the Finnish Haematology Registry and Clinical Biobank (University of Helsinki) in accordance with institutional guidelines.

### Cells and reagents

Refractory activated B-cell DLBCL (ABC-DLBCL) cell line RIVA OCI-Ly10, relapsed germinal centre B-cell DLBCL (GCB-DLBCL) cell lines OCI-Ly1, OCI-Ly7, and stage-undefined GCB-DLBCL cell lines SU-DHL-4, SU-DHL-10, and Burkitt lymphoma cell line RAJI, DAUDI were purchased from ATCC and DSMZ. GCB-DLBCL cell lines were cultured in IMDM, ABC-DLBCL and BL cell lines were cultured in RPMI 1640, both supplemented with 10% (v/v) foetal bovine serum (FBS), 2 mM L-glutamine, 1 mM sodium pyruvate, 25 mM HEPES, 100 IU/ml penicillin and 100 µg/ml streptomycin and 1x non-essential amino acids. Cells were maintained at 37°C with 5% CO₂ and passaged to maintain a density of 0.3 × 10⁶ cells/ml. Patient-derived DLBCL samples were cultured in RPMI-1640 medium supplemented with 10% (v/v) FBS, 2 mM L-glutamine, 1 mM sodium pyruvate, 10 ng/ml IL-4, 50 ng/ml CD40 ligand and 50 ng/ml B-cell Activating Factor (BAFF) at a density of 5×10^6^ cells/ml. Small molecule drugs, birinapant, ASTX660, BMS-345541, PS1145, ABT737, ABT199, A1210477, Idelalisib, Ibrutinib, and IACS010759 were purchased from SelleckChem (Supplementary table 2).

NK cells were isolated from peripheral blood mononuclear cells (PBMCs), obtained from healthy donor blood samples and cultured in NK MACS medium (Miltenyi Biotec), as described previously using either irradiated EBV-LCL feeder cells, or K562-4-1BBL-mbIL21 [56–58].

### Drug sensitization assay

Master stocks of the drugs: Bcl-2 inhibitor, ABT199 (venetoclax); Bcl-2/Bcl-X_L_ inhibitor, ABT737 (navitoclax); Mcl-1 inhibitor, A1210477; cIAP1/2 inhibitors, birinapant and ASTX660; NF-κB inhibitors BMS345541 and PS1145; Bruton’s tyrosine kinase (BTK) inhibitor, Ibrutinib; phosphoinositide-3-kinase (PI3K) inhibitor, Idelalisib; and mitochondrial oxidative phosphorylation (OXPHOS) inhibitor, IACS010759 were prepared in DMSO. DLBCL cell lines (OCI-Ly1 and OCI-Ly10) were treated with inhibitors (10 nM–1 µM; DMSO control) for 48 hours. Cell death was assessed by propidium iodide (PI) staining and flow cytometry. Sublethal concentrations were selected for subsequent co-culture assays with NK cells.

### Co-culture cytotoxicity assay

Target cells were labelled with 1 µM Tag-It Violet (BioLegend) as per the manufacturer’s protocol and plated at 2×10⁴ cells in 100 µl/well in 96-well plates. NK cells were added at indicated effector-to-target (E:T) ratios in NK MACS medium supplemented with IL-2 (500 IU/ml) to a final volume of 200 µl. After 20 hours, NK cytotoxicity was quantified by PI staining within the Tag-It⁺ population using flow cytometry.

For primary DLBCL samples, 2.5×10^5^ of Tag-It labelled cells were seeded in 100 µl per well and co-cultured with NK cells under similar conditions and different E:T ratios. Following 20 h incubation, cells were stained with APC-conjugated anti-CD19 antibody, and CD19⁺ target cell death was quantified by PI staining in the presence of counting beads using a BD Canto II flow cytometer.

### Cell viability assays

MTT assay reagents were purchased from Sigma-Aldrich and assays carried out as per manufacturer protocol. Readouts were measured at 550 nm using a Wallac Victor2 (PerkinElmer) plate reader. For PI staining, 200 µl of cell suspension was collected in 5 ml flow cytometry tubes and placed on ice. Directly before acquisition on the flow cytometer, 1 µl of PI solution (100 µg/ml in PBS) was added to the tubes and mixed using a quick vortex. For immunophenotyping, Zombie-NIR (BioLegend) was used to exclude dead cells. Zombie NIR staining was carried out using standard BioLegend staining protocol with 1:1000 dilution using PBS. Zombie-NIR staining was followed by immunofluorescent staining, as needed.

### Western Blotting

5×10⁶ cells were lysed in HEPES-based buffer containing protease and phosphatase inhibitors. Protein concentrations were determined by Bradford assay. Equal amounts of protein (30 µg) were resolved by SDS-PAGE, transferred to nitrocellulose membranes using the iBLOT gel transfer system (Invitrogen), and probed with primary and secondary antibodies (Cell Signalling Technology). Protein bands were visualized with ECL Plus western blotting detection reagent (GE Healthcare) on X-ray films.

### Generation of mb-TRAIL overexpressing CD19 CAR NK cells

Customised TRAIL plasmids (wild type-WT, death receptor 4-selective variant-DR4*v* and death receptor 5-selective variant-DR5*v*) and CD19 CAR-eGFP plasmids (Bio-Techne) containing a gene for a methotrexate-resistant dihydrofolate reductase (DHFR) mutein as a selection marker for isolation of stable transfectants, were delivered into NK cells using the non-viral, Tc-Buster transposon system (Bio-Techne) by electroporation using the MaxCyte ExPERT ATx system (MaxCyte)(Supplementary Fig. 1). On day 4 post isolation, 4×10^6^ NK cells per condition were prepared for electroporation in a final volume of 25 µl electroporation buffer (MaxCyte) and transferred to R50x3 electroporation cuvettes. Optimised concentrations of TRAIL WT-DHFR, TRAIL-DR4v-DHFR, TRAIL-DR5v-DHFR, CD19 CAR-eGFP or control DHFR-LNGFR plasmids along with MCap-mRNA-TcBuster transposase (TriLink) were added to the cuvettes and mixed gently. Cells were transfected using the ‘ETC3’ programme. Following electroporation, the NK cells were transferred to a recovery plate of 3 ml NK MACS medium containing 20 µg/ml DNAse1 (ThermoFisher), supplemented with 500 IU/ml IL-2 and 5 ng/ml IL-15 (Miltenyi Biotec) and allowed to recover overnight at 30°C. The following day, the cells were transferred back to 37°C incubation. On day 6, the transfected cells were transferred to T25 flasks. Flasks were topped up with an additional 5 ml fresh NK MACS medium supplemented with 500 IU/ml IL-2. The cells were restimulated with irradiated EBV-LCL, or, K562-4-1BBL-mbIL21 feeder cells at a 1:4, NK:feeder cell ratio and 250 nM methotrexate (Merck) was added for selection.

For surface TRAIL and CD19 CAR detection, cells were stained with Zombie-NIR viability dye, followed by fluorochrome-conjugated antibodies against TRAIL (BioLegend) and CD19 CAR detection reagents (Miltenyi) (Supplementary Table 1) and analysed by flow cytometry on a BD FACS Celesta flow cytometer.

### DLBCL patient gene expression data

Gene expression data from 552 patients with DLBCL (GSE125966) were obtained from the Gene Expression Omnibus [58]. Transcripts per million values were log-transformed, and associations between functional TRAIL receptors DR4 (TNFRSF10A), DR5 (TNFRSF10B) and apoptosis-related genes such as those encoding cIAP1 (BIRC2), cIAP2 (BIRC3), cFLIP (CFLAR), Bcl-2 (BCL2), Bcl-X_L_(BCL2L1), Mcl-1 (BCL2L3/MCL1), caspase 3 (CASP3/CPP32), caspase 7 (CASP7), caspase 8 (CASP8), caspase 9 (APAF3/CASP9), BID (BID), BIM (BCL2L11), PUMA (BBC3), and NOXA (PMAIP1) were assessed using robust linear regression (Huber’s M-estimation) with 5,000 bootstrap resamples [59]. Coefficients, two-sided p-values, and 95% confidence intervals were calculated.

### Data Analysis

Statistical analyses were performed using GraphPad Prism 9 and Python (statsmodels v0.14.0). Differences between groups were assessed using non-parametric paired tests, as appropriate. Correlation analyses were performed using Spearman’s rank method, with false discovery rate correction using the Benjamini–Hochberg procedure. Multiple non-parametric paired T test was applied for analysing cytotoxicity assays, with significance denoted by * p<0.05, ** p<0.01, *** p<0.001, and **** p<0.0001.

## 5. Results

### Inhibition of anti-apoptotic pathways sensitize NHL cells to NK cell-mediated cytotoxicity

To determine whether anti-apoptotic signalling limits NK cell cytotoxicity in NHL, we performed a targeted drug screen using OCI-Ly1 and OCI-Ly10 cells. Sublethal concentrations (<10% cell death) were established following 48 h treatment with inhibitors (10 nM-1 µM) and PI-based flow cytometry (Fig. 1A,B; Supplementary Table 2). Cells were then pre-treated for 24 h and co-cultured with ex vivo expanded NK cells at effector-to-target (E:T) ratios of 0.25:1, 0.5:1, and 1:1 for 20 h.

**Fig 1:**
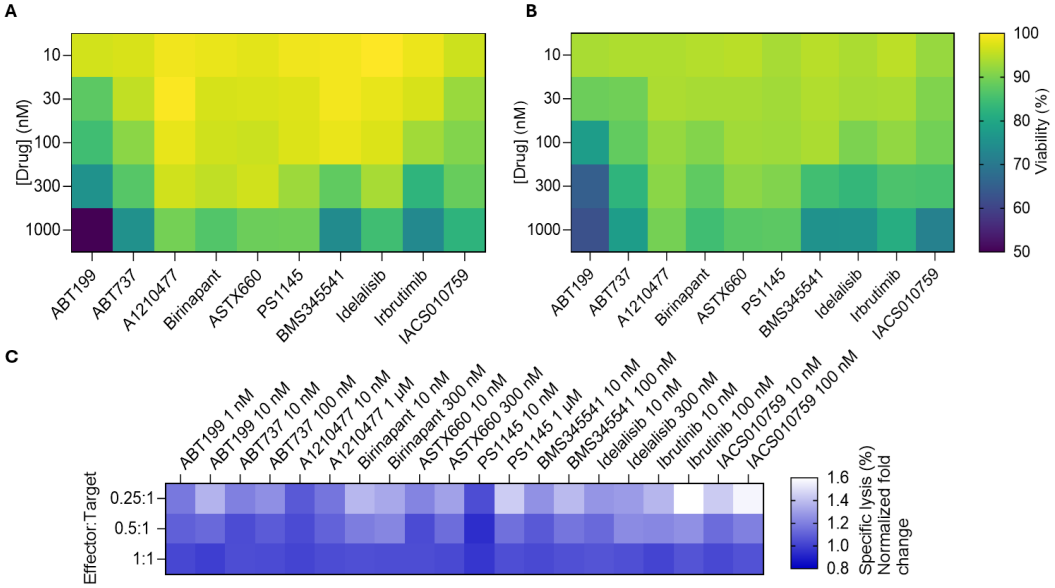
Drug screening to identify potential drug candidates that can sensitize NHL cells towards NK cell cytotoxicity. A focussed drug screening followed by co-culture assay was setup to identify top small molecule, clinically approved or investigational drugs targeting the apoptosis pathway, that can sensitize B-cell NHL cells towards NK cell mediated killing. Heatmaps showing drug screening assay results, where %viability of NHL cell lines OCI-Ly1 (A) and OCI-Ly10 (B) were initially measured against an increasing dose range of ten small molecule drugs. %viability is indicated on the colour scale bar. (C) Two sublethal doses (low and high) of the drugs were then used to treat the target cell line OCI-Ly1 prior to co-culturing them with NK cells. Heatmap showing the drugs, their respective concentrations, that sensitize OCI-Ly1 cells towards NK cell mediated killing, tested at three E:T ratios of 0.25:1, 0.5:1 and 1:1. Corresponding colour scale illustrates fold change in NK cell cytotoxicity, normalized to untreated control group, ranging from low (blue) to high (white).

Sensitization was quantified as fold increase in specific cytotoxicity relative to untreated controls (Fig. 1C). The most effective agents were ibrutinib, IACS010759, PS1145, birinapant, and venetoclax. Given the central role of cIAP1/2 in apoptosis regulation and the high NK sensitization potency of SMAC mimetics as reported in a previous study [24], subsequent analyses focused on cIAP inhibition as a strategy to enhance NK cell-mediated killing.

### Unblocking apoptosis resistance enhances NHL susceptibility to NK cell cytotoxicity across a panel of B-cell NHL cell lines

To define effective cIAP inhibition, NHL cell lines were treated with birinapant and cIAP1 degradation was assessed as a pharmacodynamic marker [60]. Partial reduction in cIAP1 was observed at 1 nM, with substantial loss at 10 nM after 4 h (Fig. 2A). This concentration did not affect NHL cell viability (MTT assay, p ≥ 0.05; Fig. 2B). In contrast, NK cells required higher concentrations (≥1 µM) for comparable cIAP1 suppression, and viability remained unaffected up to 500 nM (Fig. 2C,D).

**Fig 2:**
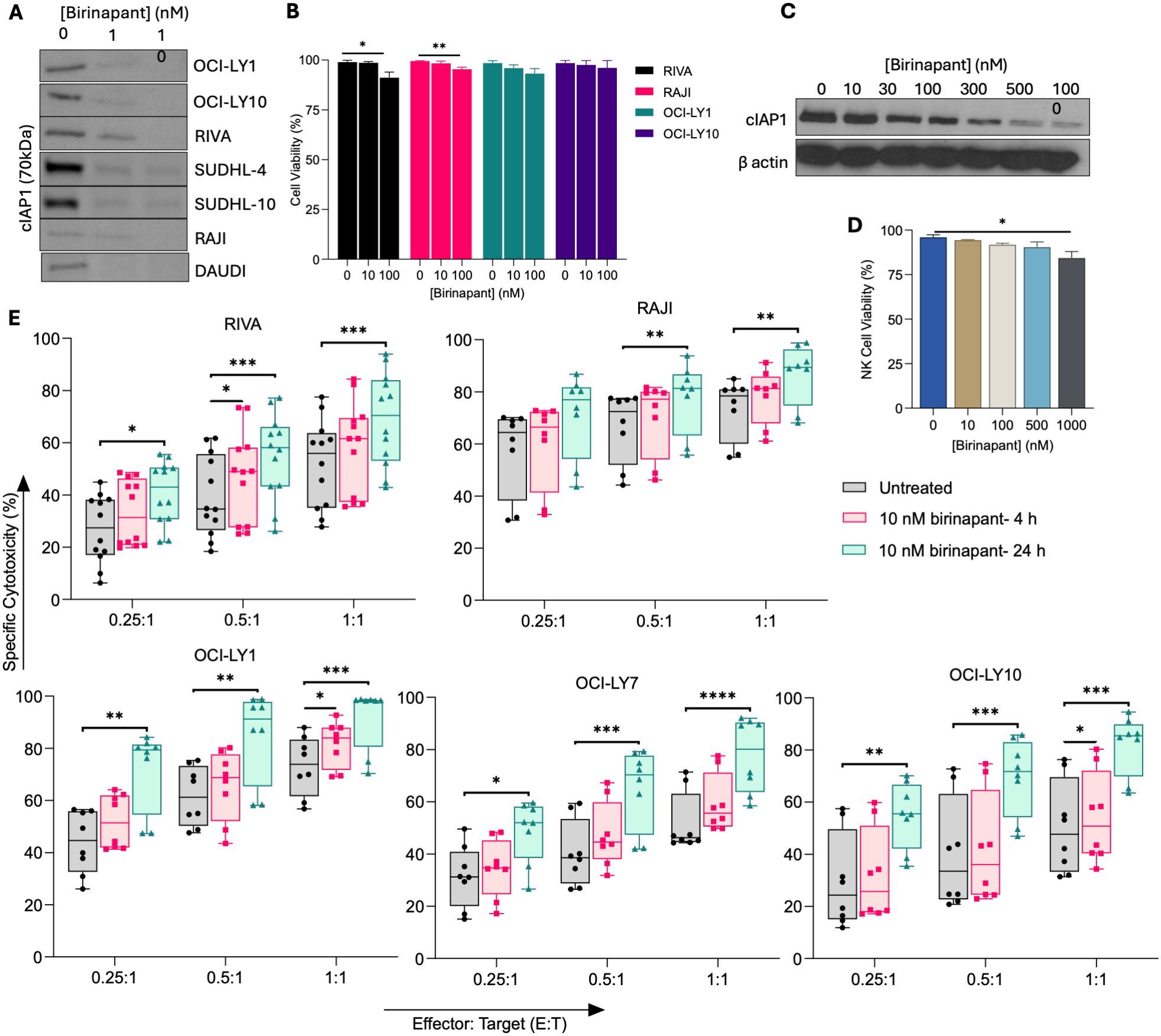
Inhibition of cIAP1 and impact of birinapant treatment on NHL cells and NK cells. (A). Target NHL cell lines OCI-Ly1, OCI-Ly10, RIVA, SU-DHL-4, SU-DHL-10, RAJI and DAUDI were treated with 1 nM and 10 nM birinapant for 4 h, following which cells were lysed and proteins were collected for western blot to detect cIAP1 degradation. 30 µg total proteins were loaded into the wells of a 10 well 8% SDS gel. 1 nM birinapant led to partial degradation of cIAP1, while 10 nM birinapant treatment resulted in substantial degradation of cIAP1 in all the seven cell lines tested. (B). MTT assay results, following treatment of NHL cell lines RIVA, RAJI, OCI-Ly1 and OCI-Ly10 with 10 and 100 nM birinapant for 24 h showed that 10 nM birinapant is well tolerated by all four cell lines tested, while 100 nM treatment resulted in significant loss of viability for RIVA and RAJI cells, but not for OCI-Ly1 or OCI-Ly10 cells. (C) Peripheral blood NK (PB-NK) cells were treated with 10-1000 nM birinapant for 24 h and cell lysed to collect total cell proteins for western blot. 30 µg whole cell protein was loaded on 10 well 8% SDS gel. Results showed that 10 nM birinapant barely leads to any cIAP1 degradation in the NK cells, while a substantial degradation could be observed at 1000 nM. (D) MTT assay results showed that NK cells can tolerate up to at least 500 nM birinapant without significant loss of viability (n=4). (E) Finally, NHL cells RIVA, RAJI, OCI-Ly1, OCI-Ly7 and OCI-Ly10 were pre-treated with 10 nM sublethal dose of birinapant for 4 h or 24 h. Post treatment, cells were collected, washed and labelled with Tag-IT cell tracking dye prior to setting up 20 h co-culture assays with ex vivo expanded PB-NK cells. NHL cell death was measured using propidium iodide staining. Cytotoxicity assay results showed that a 24 h birinapant pre-treatment consistently sensitized the NHL cells towards NK cell mediated cytotoxicity, while the 4 h birinapant pre-treatment did not result in a consistent sensitization (n=6). Error bars indicate standard error of mean (SEM). Statistical significance is defined as * p<0.05, ** p<0.01, *** p<0.001, and **** p<0.0001.

Next, the panel of NHL cell lines were pre-treated with 10 nM birinapant for either 4 h, or for 24 h, followed by co-culture assays with NK cells. Pre-treatment with 10 nM birinapant for 4 h resulted in modest and variable sensitization to NK cytotoxicity, whereas 24 h pre-treatment consistently enhanced NK-mediated killing across all effector-to-target ratios (Fig. 2E). To prevent NK cell exposure to birinapant treatment, and to ensure that any sensitizing effect was specific to the action of the drug, birinapant was washed out prior to co-culture. Notably, direct exposure of NK cells to 10 nM birinapant during co-culture did not impair cytotoxic function (Supplementary Fig. 2), indicating selective sensitization of NHL cells to cIAP inhibition.

### Death receptor pathways play a key role in the enhanced NK cell cytotoxicity towards the small molecule sensitized NHL cells

To determine whether birinapant enhances immune recognition by target cells, OCI-Ly1 and OCI-Ly10 cells were treated with 10 nM birinapant for 24 h and analysed for NK ligand expression. No significant changes were observed in HLA class I molecules, stress ligands (MICA/B, ULBPs), or PD-L1 (Fig. 3A,B). Similarly, treatment of NK cells with 10 nM birinapant did not alter the expression of activating or inhibitory receptors (CD16, NKG2D, NKp30, NKp46, NKG2A, KIRs, PD-1, TIGIT) or cytokine production (TNF, IFNγ) (Supplementary Fig. 3), indicating that cIAP inhibition does not directly modulate NK phenotype.

**Fig 3:**
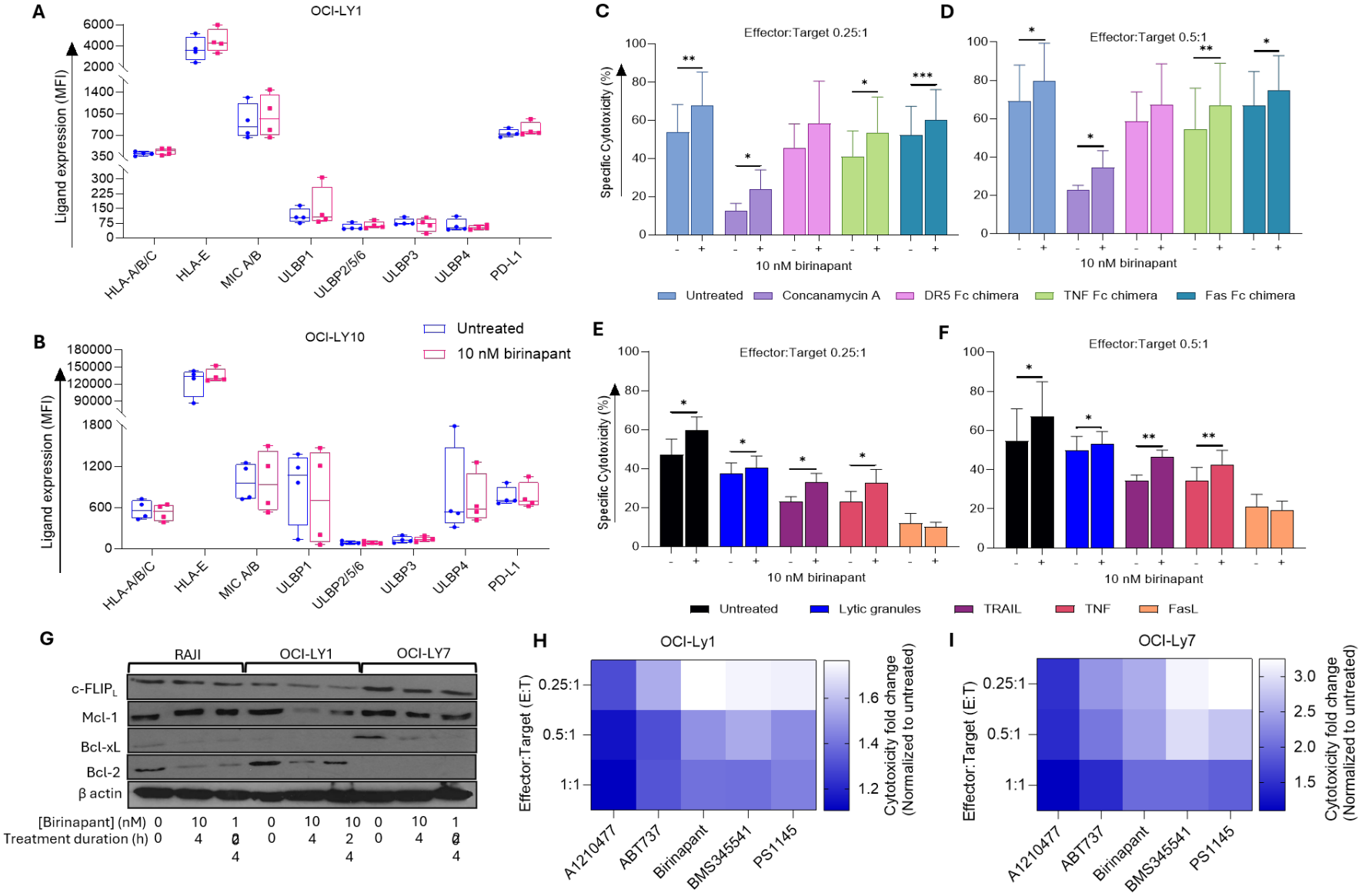
Identifying the mechanism of NHL cell sensitization to NK cell cytotoxicity. (A-B) Effect of cIAP1 inhibition on the expression of NK ligands and death receptors on NHL target cell lines OCI-Ly1(A) and OCI-Ly10 (B), following 10 nM birinapant treatment for 24 h. (C-D) Identification of the primary cytotoxic axis that unleashes enhanced NK cell cytotoxicity upon cIAP inhibition in the NHL cells, using single agents to block one NK cytotoxic axis at a time. NK cells were treated with inhibitors of perforin granzyme-Concanamycin A, or Fc chimera receptors against the NK apoptosis ligands-TNF, TRAIL and Fas, followed by co-culture with OCI-Ly1 cells +/- 10 nM birinapant pre-treatment for 24 h (n=4) at E:T ratio 0.25:1 (C) and 0.5:1 (D). (E-F) Combination treatment, where all NK cell cytotoxic axes were blocked except one, at a time, followed by co-culture with OCI-Ly1 cells +/- 10 nM birinapant pre-treatment for 24 h (n=4) at E:T ratio 0.25:1 (E) and 0.5:1 (F). (G) Western blot results confirming role of cIAP1 inhibition in down regulation of anti-apoptotic proteins controlled by NF-kB, such as Bcl-2, Bcl-X_L_, Mcl-1 and c-FLIP_L_ in NHL cell lines RAJI, OCI-Ly1 and OCI-Ly7, following 10 nM birinapant treatment for 4 h vs 24 h. (H-I) Validating the involvement of NF-kB in the sensitization mechanism, using upstream NF-kB inhibitors-BMS345541 and PS1145, and inhibitors of individual downstream NF-kB anti-apoptotic target proteins-Bcl-2 and Bcl-X_L_ (ABT737), and Mcl-1 (A1210477). NHL cells OCI-Ly1 (H) and OCI-Ly7 (I) cells were treated with the above for 24 h. 10 nM birinapant treatment was used as control group. Post treatment, NHL cells were co-cultured with NK cells. Cytotoxicity assay results showed that upstream NF-kB inhibition resulted in enhanced NK cell sensitization of the target NHL cells, comparable to cIAP1 inhibition, while inhibition of individual anti-apoptotic proteins resulted in a partial sensitization (n=4). Error bars indicate standard error of mean (SEM). Statistical significance is defined as * p<0.05, ** p<0.01, *** p<0.001, and **** p<0.0001.

The absence in alteration of NK ligand expression on NHL cells following birinapant exposure indicated that the enhanced cytotoxicity observed was unlikely due to better recognition of the NHL cells, but rather by increased sensitivity to NK induced killing. To determine which cytotoxic pathway(s) contributed to enhanced NK cell-mediated killing, cytotoxic effectors were targeted individually or in combination. The perforin and granzyme axis was inhibited with concanamycin A, which inhibits the vacuolar type H^+^ ATPase and thus blocks lytic granule acidification, while death ligands were blocked using soluble, Fc-chimera receptors against TRAIL, TNF, and FasL by incubating NK cells with the inhibitors for 30 minutes prior to and during the co-culture with NHL target cells. Blocking TRAIL abrogated birinapant-induced sensitization, whereas inhibition of perforin/granzyme, TNF, or FasL alone had minimal effect (Fig. 3C,D). Conversely, when pathways were isolated, enhanced killing of birinapant-treated targets was mediated by TRAIL, TNF, and lytic granules, with no significant contribution from FasL (Fig. 3E,F).

Collectively, these data indicate that cIAP inhibition enhances NK cell cytotoxicity primarily through increased susceptibility of NHL cells to TRAIL- and TNF-mediated apoptosis rather than altered immune recognition.

### cIAP inhibition sensitizes NHL cells via suppression of NF-κB signalling

Given the role of cIAP1/2 in regulating NF-κB activity, we assessed the expression of NF-κB-dependent anti-apoptotic proteins following birinapant treatment. Exposure to 10 nM birinapant resulted in downregulation of Bcl-2, Bcl-X_L_, Mcl-1, and c-FLIP in multiple NHL cell lines (Fig. 3G).

To confirm the involvement of NF-κB signalling, NHL cells were treated with either upstream inhibitor of activators of NF-κB such as BMS345541 (selective inhibitor of the catalytic subunits of the IKK complex) and PS1145 (inhibitor of IκBα phosphorylation), or with inhibitors of downstream anti-apoptotic protein targets of NF-κB such as ABT737 (Bcl-2 and Bcl-X_L_) and A1210477 (Mcl-1), followed by NK cell co-culture assays. IKK inhibition recapitulated the sensitization observed with birinapant, whereas targeting individual anti-apoptotic proteins produced only partial effects (Fig. 3H,I) as expected from the varying expression pattern and partially redundant biological roles (e.g. Bcl-X_L_ and Bcl-2) of these proteins.

These findings indicate that cIAP inhibition enhances NK cell-mediated cytotoxicity primarily through repression of NF-κB-driven survival pathways.

### mb-TRAIL engineering further enhances NK cell efficacy against pre-sensitized NHL cell lines and primary DLBCL patient derived samples

Previous studies have reported that NK cells are able to eliminate multiple tumour cells in succession and during this “serial killing” activity NK cells switch from granule-mediated killing to death receptor-mediated killing [61,62]. However, due to an insufficient concentration of ligand at the cell surface the contribution of death ligands to serial killing is limited, with typically no more than a single kill [61]. Given the limited contribution of endogenous death ligands during NK cell serial killing, we investigated whether enforced TRAIL expression could further enhance cytotoxicity against cIAP-inhibited NHL cells. NK cells were engineered to express WT-TRAIL using a Tc-Buster transposon system and expanded *ex vivo*. Stable TRAIL expression was observed from day 4 and maintained through day 16 post electroporation (Fig. 4A). These WT-TRAIL overexpressing NK cells demonstrated significantly enhanced cytotoxicity against control NK cells, with birinapant-pretreatment of the NHL cell lines further increasing their cytotoxicity, particularly at lower effector-to-target ratios (Fig. 4B–F). To assess clinical relevance, primary DLBCL samples (n=5) were evaluated. Although higher birinapant concentrations (100 nM) were required to achieve cIAP1 suppression in primary patient derived CD19⁺ cells (Fig. 4H), IAP inhibition significantly sensitized patient derived DLBCL cells to TRAIL-engineered NK cell cytotoxicity (Fig. 4G).

**Fig 4:**
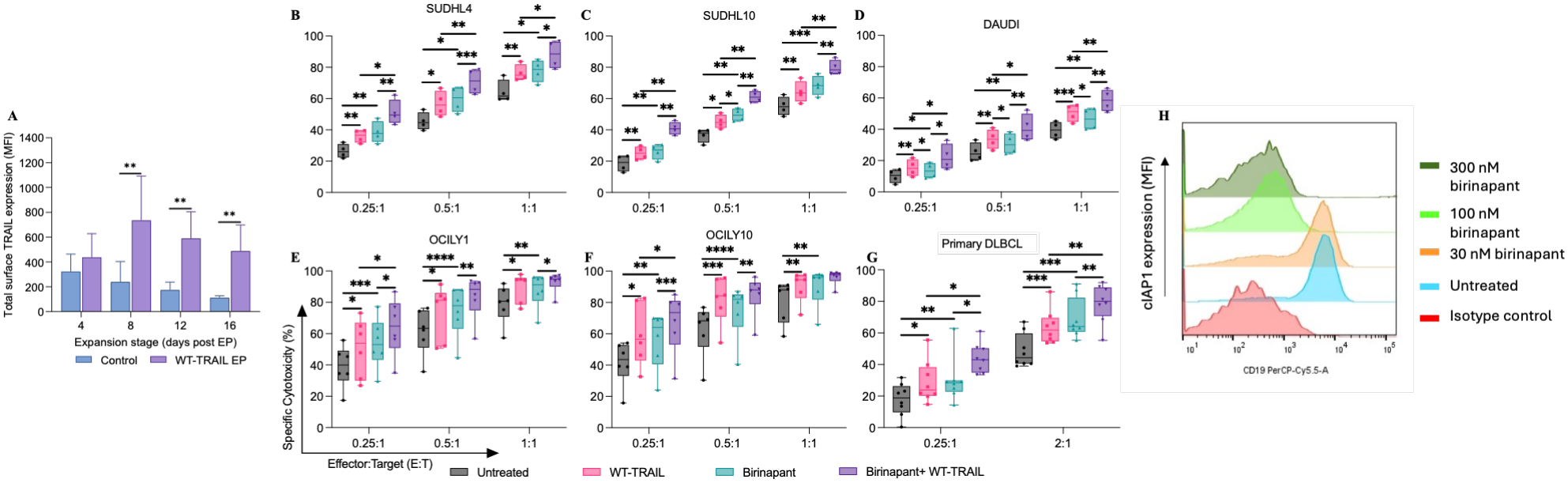
Overexpression of WT-TRAIL on NK cells combined with cIAP inhibition in NHL cells further enhance the cytotoxic potential of the NK cells. (A) NK cells were engineered to ectopically overexpress TRAIL stably, using wild-type (WT) plasmid delivered using a Tc-Buster transposon system by electroporation. NK cell surface TRAIL was measured on day 4, 8, 12 and 16 post electroporation (EP). Using a phycoerythrin (PE)-conjugated TRAIL antibody, total TRAIL on the NK cells was measured by flow cytometry. (B-F) NHL cell lines SU-DHL-4, SU-DHL-10, DAUDI, OCI-Ly1 and OCI-Ly10, respectively were pre-treated with 10 nM birinapant and co-cultured with control or WT-TRAIL electroporated NK cells, for 20 h. Birinapant treatment combined with TRAIL showed the highest sensitization, as compared to TRAIL NK or birinapant treatment alone (n=6). (G) Validation of in vitro findings using primary DLBCL patient samples and WT-TRAIL engineered NK cells. Patient derived DLBCL cells +/- 100 nM birinapant treatment for 24 h were co-cultured with control or WT-TRAIL electroporated NK cells for 20 h (n=5). (H) Representative image showing detection of cIAP inhibition in primary DLBCL patient sample upon treatment with 30 nM-300 nM birinapant for 24 h. Error bars indicate standard error of mean (SEM). Statistical significance is defined as * p<0.05, ** p<0.01, *** p<0.001, and **** p<0.0001.

### Death receptor expression positively corelates with anti-apoptotic programs in DLBCL patients

Expression of TRAIL receptors, particularly TRAIL-R1 (DR4/TNFRSF10A) and TRAIL-R2 (DR5/TNFRSF10B), can significantly differ among DLBCL patients [63–65]. Additionally, sequestration of TRAIL by the regulatory, decoy receptors (DcRs), TRAIL-R3 (DcR1) and TRAIL-R4 (DcR2), has been shown to be a mechanism of apoptosis resistance in various haematological malignancies, including NHL [66–68]. Given the variability in TRAIL receptor expression on these target cells, receptor-selective TRAIL variants [69,70] were also tested. NHL cell lines expressed both DR4 and DR5, with higher baseline DR4 levels that were not altered by birinapant exposure (Fig. 5A,B). NK cells expressing DR4-selective TRAIL (DR4v) showed enhanced cytotoxicity in combination with birinapant, trending similar to WT-TRAIL NK cells (Fig. 5C,E,F). In contrast, DR5-selective TRAIL (DR5v) conferred limited additional benefit, consistent with lower DR5 expression (Fig. 5D,G,H). This data demonstrates that TRAIL overexpression, particularly via receptor specific targeting, potentiates NK cell cytotoxicity against cIAP-inhibited NHL cells. While recent studies using CRISPR screenings have identified death receptor signalling through FADD and TRAIL-R2/DR5 as significant mediators of CAR-T cell mediated cytotoxicity [23,24], potential alterations in the expression of the extrinsic apoptosis pathway and its regulators in B-cell NHL is not well understood. To assess the clinical relevance of extrinsic apoptosis signalling, publicly available RNA sequencing datasets were analysed. In the TCGA DLBCL cohort, DR4 expression remained stable across disease stages, whereas DR5 expression increased with disease progression (Supplementary Fig. 4A,B).

**Fig 5:**
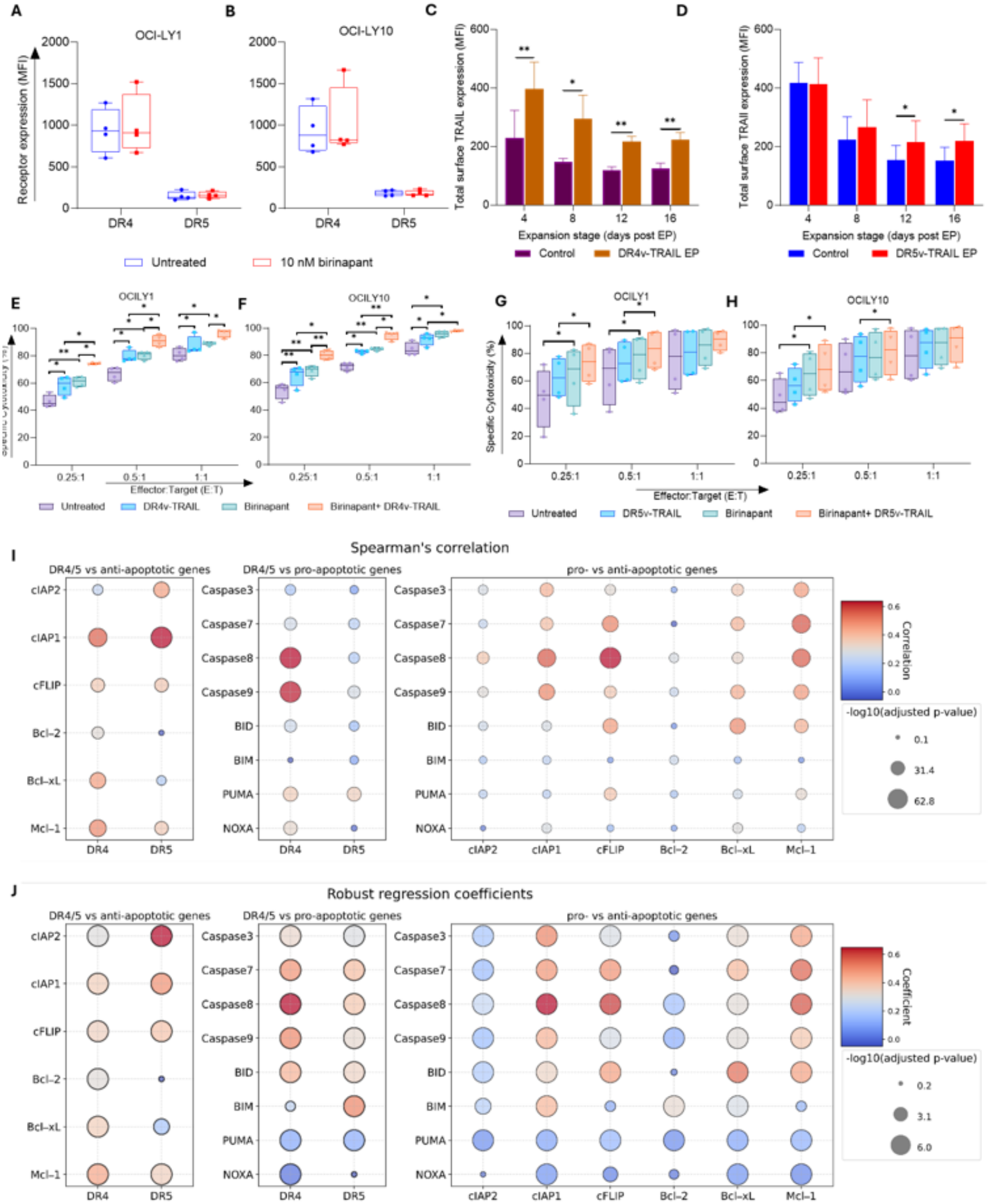
Death receptor specific TRAIL variant engineered NK cells show enhanced NHL cell killing. (A-B) Effect of birinapant treatment on death receptor expression in OCI-Ly1 (A) and OCI-Ly10 (B) cells. (C) DR4v-TRAIL-DHFR transfection resulted in consistent enhancement of total surface TRAIL expression on the NK cells between day 4 till day 16 post-electroporation (n=4). (D) NK cells transfected with DR5v-TRAIL-DHFR plasmids showed overexpression of surface TRAIL, between day 12 till day 16, post electroporation (n=4). (E-F) Cytotoxicity assay results of NHL cells OCI-Ly1 and OCI-Ly10 pre-treated with 10 nM birinapant and co-cultured with control or DR4v-TRAIL electroporated NK cells for 20 h, demonstrated enhanced sensitization of the birinapant exposed target cells to DR4v-TRAIL NK cells (n=4). (G-H) Engineering NK cells with DR5v-TRAIL did not result in consistent enhancement in NK cell cytotoxicity when co-cultured with NHL cells OCI-Ly1 and OCI-Ly10 pre-treated with 10 nM birinapant (n=4). Error bars indicate standard error of mean (SEM). Statistical significance is defined as * p<0.05, and ** p<0.01. (I-J) Corelation between death receptors DR4/5 and various anti- and pro-apoptotic genes from primary DLBCL patient samples from GOYA clinical trial.

Correlation analysis of 552 DLBCL samples (GEO: GSE125966) demonstrated significant positive associations between death receptor expression and anti-apoptotic genes. DR4 expression correlated with cIAP1, cFLIP, Bcl-X_L_, and Mcl-1, while DR5 showed similar associations, except for Bcl-2. In contrast, fewer and weaker correlations were observed with pro-apoptotic genes, with notable associations between DR4 and caspase-8/9, and between DR5 and PUMA and caspase-9 (Fig. 5I; Supplementary Table 3). Robust regression analysis confirmed these findings, with strong associations between DR4/DR5 and key anti-apoptotic regulators, particularly cIAP1/2, Bcl-X_L_, and Mcl-1, whereas Bcl-2 showed minimal association (Fig. 5J; Supplementary Table 4).

Notably, anti-apoptotic genes also positively correlated with pro-apoptotic mediators, including caspases and BH3-only proteins, suggesting coordinated regulation of apoptotic pathways. Collectively, these data indicate that death receptor expression in DLBCL is coupled with elevated anti-apoptotic signalling, potentially contributing to resistance to TRAIL-mediated cytotoxicity.

### mb-TRAIL armouring CD19 CAR-NK cells enhance their potency against aggressive NHL cells

Due to the promise of CD19 CAR NK therapy as a novel therapeutic for relapsed/refractory-NHL, we examined whether the cytotoxicity of CD19 CAR NK cells could be further enhanced when combined with mb-TRAIL overexpression against NHL cells that were pre-sensitized with birinapant. NK cells were engineered to express a CD19 directed CAR alone or together with mb-WT-TRAIL and expanded *ex vivo*. Their cytotoxicity against birinapant treated target cells was then examined. CAR and TRAIL expression was confirmed by flow cytometry for both single modified (CAR or TRAIL alone) and dual-modified (CAR+TRAIL) NK cells (Fig. 6A,B). At a 1:1 E:T ratio, CAR NK alone and TRAIL NK alone both demonstrated similarly increased cytotoxicity against OCI-Ly10 target cells compared to control NK cells. However, the combined modification of CAR+WT-TRAIL over-expression resulted in consistently higher target cell lysis across all E:T ratios (Fig. 6 C).

**Fig. 6:**
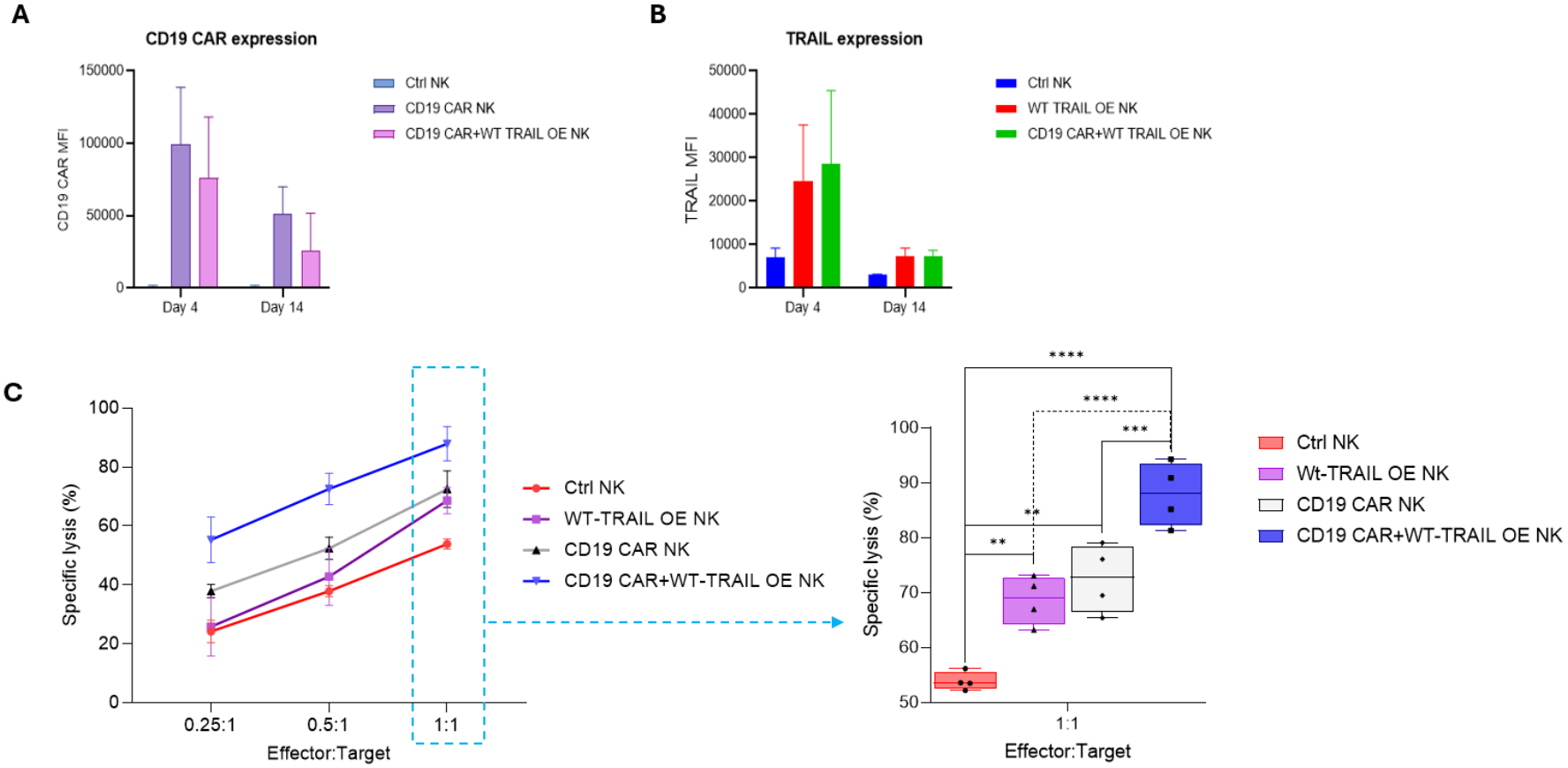
mb-TRAIL armoring CD19 CAR-NK cells potentiates CAR NK cell efficacy. (A-B) Donor derived PBNK cells were engineered to express either CD19 CAR, or WT mb-TRAIL, or both CD19 CAR and WT-TRAIL. CAR expression was confirmed by flow cytometry on day 4 and 14 post EP using CD19 CAR detection reagents, while mb-TRAIL overexpression was confirmed as before. (C) Cytotoxicity assay results of NHL cells OCI-Ly10 pre-treated with 10 nM birinapant and co-cultured with control, WT-TRAIL, CD19 CAR or CD19 CAR+WT-TRAIL engineered NK cells for 20 h, demonstrated significantly enhanced sensitization of the birinapant exposed target cells to CD19 CAR+WT-TRAIL NK cells at 1:1 effector: target ratio compared to control, CD19 CAR alone or WT-TRAIL alone groups (n=4). Statistical significance is defined as * p<0.05, ** p<0.01, *** p<0.001, and **** p<0.0001.

## 7. Discussion

Clinical trials have demonstrated the efficacy of both non-engineered and CAR-NK cells in treating aggressive lymphoid malignancies, like DLBCL. However, intrinsic resistance to apoptosis remains a key barrier to optimal cytotoxicity [47,48]. For example, Bcl-2 alterations in large B-cell lymphoma are associated with shorter complete remission (CR) and overall survival (OS) following CD19-CAR-T therapy, as reported by Lee and colleagues [71], highlighting the need to overcome tumour-intrinsic survival pathways.

Consistent with this, we show that targeting anti-apoptotic signalling enhances NK cell-mediated cytotoxicity. While our work here was limited to using the SMAC mimetic birinipant, the focussed drug screening revealed the potential for utilising a number of alternative small molecule inhibitors targeting the extrinsic or intrinsic apoptosis pathways. For example, from the initial drug candidates screened here, BTK inhibitor Ibrutinib, Bcl-2 inhibitor Venetoclax, iκB inhibitor PS1145 demonstrated comparable levels of NHL sensitization to effector cell killing. However, while direct inhibition of Bcl-2 and, to a lesser extent, Mcl-1 improved killing, upstream inhibition of cIAP1/2 or NF-κB produced a more robust sensitization and so led to our initial focus on birinipant. This approach may also be advantageous given the heterogeneity of Bcl-2 family dependencies across NHL subtypes [72–74] and the initially reported negative effects of BH3 mimetics on CAR-T/NK cell fitness [75,76]. In contrast, our findings show cIAP inhibition appears better tolerated by primary NK cells in vitro. Although early studies had suggested potential T-cell toxicity [77,78], subsequent work demonstrated preserved or even enhanced immune function, potentially via activation of non-canonical NF-κB signalling following cIAP degradation, finally leading to T cell survival and efficacy [79–81].

Recent studies have highlighted TRAIL as a key mediator of immune cell cytotoxicity, a role that may have been previously underestimated [82,83] likely due to the widespread resistance of many cancers, including NHL, to soluble recombinant TRAIL [84,85]. However, unlike soluble TRAIL and TRAIL-receptor agonists, mb-TRAIL induces enhanced receptor clustering, leading to superior efficacy, targeted tumour delivery and a superior pharmacokinetic profile with greater persistence [85,86]. In this context, our findings demonstrate that cIAP inhibition enhances NK cell cytotoxicity by increasing tumour susceptibility to death ligand-mediated apoptosis, predominantly via mb-TRAIL and, to a lesser extent, TNF, while blocking the FasL interaction using Fas-Fc chimera had minimal role in the sensitization. This is consistent with earlier studies reporting that *FasLG* was dispensable for CD19 CAR-T and CAR-NK cell cytotoxicity against B-cell lymphoma/leukaemia cells [87]. Notably, in our model, the sensitization is not driven by changes in NK receptor-ligand interactions but rather by reversal of tumour-intrinsic resistance mechanisms. In apoptosis-resistant malignancies, engagement of death receptors can paradoxically activate NF-κB-dependent survival signalling through cIAPs [88,89]. cIAP inhibition likely disrupts this feedback loop, thereby restoring sensitivity to TRAIL- and TNF-mediated killing [90,91]. Consistent with this, recent CRISPR-based studies have also identified death receptor signalling components, including FADD and TNFRSF10B, as critical mediators of CAR-T cell cytotoxicity [24]. Apart from IAPs, our findings may also be extended to targeting additional regulators of death receptor signalling such as cFLIP, known to be overexpressed in DLBCL, most prominently in the more aggressive ABC subtype. In a recent study, deletion of *CFLAR* gene sensitized ABC-DLBCL cells to recombinant TRAIL-induced apoptosis, whereas cFLIP-proficient cells were largely unaffected, indicating that death receptor signalling can execute apoptosis independently of the intrinsic pathway [92]. This suggests that, alongside cIAP-dependent NF-κB survival signalling, cFLIP may set a second threshold for TRAIL sensitivity, and a potent TRAIL presentation through mb-TRAIL, combined with lowering such thresholds may further enhance CD19 CAR NK potency, particularly against ABC-DLBCL.

We further demonstrate that enforced TRAIL overexpression significantly augments NK cell cytotoxicity. The two primary mechanisms for inducing apoptosis in target cells by NK cells include granzyme B-mediated cytotoxicity and death receptor-mediated cytotoxicity. Granzyme B (GrB) is released from NK cells upon degranulation, and enters target cells through perforin pores, leading to caspase activation and apoptosis. Interestingly, granzyme B resistance has also been reported as a mechanism of evasion in aggressive B-NHLs, including DLBCL and BL. SERPINB9, an endogenous GrB inhibitor, has been found to be uniformly expressed at high level across B-cell NHLs including CLL, DLBCL, FL and MCL patients as well as both GCB- and most ABC-type DLBCL cell lines, as compared to other cancer types tested, and its knockdown sensitizes DLBCL cells to CAR T cell-mediated killing [93]. High SERPINB9 abundance has likewise been associated with poor response to CD19-directed T-cell therapies across B-NHL cell lines [94]. Together, these findings suggest that in GrB-resistant cells, TRAIL may provide an alternative route to induce cell death, provided the death receptor pathway remains intact, and in conjunction with the enhanced killing we observed with mb-TRAIL NK cells against these GCB- and ABC-DLBCL cell lines, reflect at least in part, engagement of this GrB-independent mechanism. In contrast, for GrB-sensitive cells, GrB and TRAIL may potentially act synergistically. Additionally, as NK cells transition from granule-mediated to death receptor mediated killing during serial engagement [62], enforced TRAIL overexpression may further boost serial NK killing once GrB stores are depleted. Further support to our findings was presented by Iyori et al., who found that induced DR4 and/or DR5-deficiency in T-cell lymphoma and melanoma mouse models reduced NK cell cytotoxicity, supporting the critical role of TRAIL in mediating NK cell responses against tumours [95]. This enhanced potency is highly interesting in the context of cancer immunotherapy, since mb-TRAIL can facilitate targeted delivery to tumour cells, avoiding off-site activities of sTRAIL.

Moreover, TRAIL-based approaches may help overcome antigen escape, a major limitation of CAR therapies [96,97] and could further complement multi-target strategies such as dual CAR approaches [98]. A very recent study by Lin et al. showed that higher tumoral Fas expression was associated with improved CAR-T therapy outcomes in CD19^low^ DLBCL patients. In a mixed CD19^+^/CD19^-^ lymphoma model, CAR-T cells activated by the CD19^+^ cells eliminated CD19^-^ cells using a contact-dependent Fas-FasL mediated bystander mechanism. Interestingly, the study also reported that birinapant further potentiated this bystander killing, increasing tumour regression in immunocompetent mouse model from 18% to 44% [99]. These findings further support our hypothesis in principle that leveraging the death receptor axis can mitigate antigen escape and synergise with CAR-NK cell efficacy in relapsed/refractory DLBCL.

In conclusion, our results show that arming CD19 CAR NK cells with mb-TRAIL, combined with a small molecule inhibitor targeting the apoptosis pathway is a translationally promising strategy for treating aggressive B-cell NHL. This combinatorial approach leverages the natural cytotoxicity of NK cells while overcoming the challenges posed by the tumour environment and its immune evasion mechanisms.

## 8. Acknowledgements

The authors acknowledge the core facilities of the University of Galway Flow Cytometry Facility and the flow cytometry unit at ONK Therapeutics Ltd. We also thank the Advanced Therapies and Cancers (ATC) healthy donor clinic at University Hospital Galway for supplying healthy donor blood samples. This work could not have been completed without the generous support from Blood Cancer Biobank Ireland (University of Galway) and the Finnish Haematology Registry and Clinical Biobank (University of Helsinki) for supply of patient materials.

Work by SK is supported by Research Ireland, formally Irish Research Council Employment-based Postgraduate Programme (grant ID. EBPPG/2021/74); Work by LD is supported by Research Ireland, formally Irish Research Council, Postgraduate Scholarship (grant ID. GOIPG/2024/4109); The project received funding from Blood Cancer Network Ireland (14-ICS-B3042). This project has also received funding from the European Union’s Horizon2020-DISCOVER-RISE and Horizon Europe-MSCA-SE research and innovation programme under grant agreement Nos. 777995 and 101130240. Views and opinions expressed are however those of the author(s) only and do not necessarily reflect those of the European Union. Neither the European Union nor the granting authority can be held responsible for them.

## 9. Authorship contribution

Project supervision**-** ES and MOD; Experiments- SK; Data curation and analysis- SK, JUV; Manuscript writing and editing- SK, ES, MOD, JUV, LD; Material availability made by- ES, MOD, CAH; Funding acquisition- SK, MOD, ES.

## References

[1] Wang SS. Epidemiology and etiology of diffuse large B-cell lymphoma. Semin Hematol 2023;60:255–66. 10.1053/j.seminhematol.2023.11.004.

[2] Shankland KR, Armitage JO, Hancock BW. Non-Hodgkin lymphoma. The Lancet 2012;380:848–57. 10.1016/S0140-6736(12)60605-9.

[3] Susanibar-Adaniya S, Barta SK. 2021 Update on Diffuse large B cell lymphoma: A review of current data and potential applications on risk stratification and management. Am J Hematol 2021;96:617–29. 10.1002/ajh.26151.

[4] Morschhauser F, Salles G, Sehn LH, Herrera AF, Friedberg JW, Trněný M, et al. Five-Year Outcomes of the POLARIX Study Comparing Pola-R-CHP and R-CHOP in Patients With Diffuse Large B-Cell Lymphoma. Journal of Clinical Oncology 2025;43:3698–705. 10.1200/JCO-25-00925.

[5] Tilly H, Morschhauser F, Sehn LH, Friedberg JW, Trněný M, Sharman JP, et al. Polatuzumab Vedotin in Previously Untreated Diffuse Large B-Cell Lymphoma. New England Journal of Medicine 2022;386:351–63. 10.1056/NEJMoa2115304.

[6] Wu C, Song Q, Gao S, Wu S. Targeting HDACs for diffuse large B-cell lymphoma therapy. Sci Rep 2024;14:289. 10.1038/s41598-023-50956-x.

[7] Epperla N, Badar T, Szabo A, Vaughn J, Borson S, Saini NY, et al. Postrelapse survival in diffuse large B-cell lymphoma after therapy failure following autologous transplantation. Blood Adv 2019;3:1661–9. 10.1182/bloodadvances.2019000102.

[8] Broséus J, Chen G, Hergalant S, Ramstein G, Mounier N, Guéant J-L, et al. Relapsed diffuse large B-cell lymphoma present different genomic profiles between early and late relapses. Oncotarget 2016;7:83987–4002. 10.18632/oncotarget.9793.

[9] Guglielmi C, Gomez F, Philip T, Hagenbeek A, Martelli M, Sebban C, et al. Time to relapse has prognostic value in patients with aggressive lymphoma enrolled onto the Parma trial. Journal of Clinical Oncology 1998;16:3264–9. 10.1200/JCO.1998.16.10.3264.

[10] Kesireddy M, Lunning MA. Relapsed or Refractory Diffuse Large B-Cell Lymphoma: “Dazed and Confused.” Oncology 2022;36:366–75. 10.46883/2022.25920963.

[11] Larouche J-F, Berger F, Chassagne-Clément C, Ffrench M, Callet-Bauchu E, Sebban C, et al. Lymphoma Recurrence 5 Years or Later Following Diffuse Large B-Cell Lymphoma: Clinical Characteristics and Outcome. Journal of Clinical Oncology 2010;28:2094–100. 10.1200/JCO.2009.24.5860.

[12] Harrysson S, Eloranta S, Ekberg S, Enblad G, Jerkeman M, Wahlin BE, et al. Incidence of relapsed/refractory diffuse large B-cell lymphoma (DLBCL) including CNS relapse in a population-based cohort of 4243 patients in Sweden. Blood Cancer J 2021;11:9. 10.1038/s41408-020-00403-1.

[13] Tun AM, Wang Y, Maliske S, Micallef I, Inwards DJ, Habermann TM, et al. Autologous Stem Cell Transplant in Fit Patients With Late Relapsed Diffuse Large B-Cell Lymphoma That Responded to Salvage Chemotherapy. Transplant Cell Ther 2024;30:1001.e1–1001.e12. 10.1016/j.jtct.2024.07.008.

[14] Cappell KM, Kochenderfer JN. Long-term outcomes following CAR T cell therapy: what we know so far. Nat Rev Clin Oncol 2023;20:359–71. 10.1038/s41571-023-00754-1.

[15] Bhaskar ST, Dholaria B, Savani BN, Sengsayadeth S, Oluwole O. Overview of approved CAR-T products and utility in clinical practice. Clin Hematol Int 2024;6:93–9. 10.46989/001c.124277.

[16] Sterner RC, Sterner RM. CAR-T cell therapy: current limitations and potential strategies. Blood Cancer J 2021;11:69. 10.1038/s41408-021-00459-7.

[17] June CH, O’Connor RS, Kawalekar OU, Ghassemi S, Milone MC. CAR T cell immunotherapy for human cancer. Science (1979) 2018;359:1361–5. 10.1126/science.aar6711.

[18] Chen Y-J, Abila B, Mostafa Kamel Y. CAR-T: What Is Next? Cancers (Basel) 2023;15:663. 10.3390/cancers15030663.

[19] Locke FL, Miklos DB, Jacobson CA, Perales M-A, Kersten M-J, Oluwole OO, et al. Axicabtagene Ciloleucel as Second-Line Therapy for Large B-Cell Lymphoma. New England Journal of Medicine 2022;386:640–54. 10.1056/NEJMoa2116133.

[20] Kamdar M, Solomon SR, Arnason J, Johnston PB, Glass B, Bachanova V, et al. Lisocabtagene maraleucel versus standard of care with salvage chemotherapy followed by autologous stem cell transplantation as second-line treatment in patients with relapsed or refractory large B-cell lymphoma (TRANSFORM): results from an interim analysis of an open-label, randomised, phase 3 trial. The Lancet 2022;399:2294–308. 10.1016/S0140-6736(22)00662-6.

[21] Qin H, Dong Z, Wang X, Cheng WA, Wen F, Xue W, et al. CAR T cells targeting BAFF-R can overcome CD19 antigen loss in B cell malignancies. Sci Transl Med 2019;11. 10.1126/scitranslmed.aaw9414.

[22] Singh N, Lee YG, Shestova O, Ravikumar P, Hayer KE, Hong SJ, et al. Impaired Death Receptor Signaling in Leukemia Causes Antigen-Independent Resistance by Inducing CAR T-cell Dysfunction. Cancer Discov 2020;10:552–67. 10.1158/2159-8290.CD-19-0813.

[23] Ruella M, Korell F, Porazzi P, Maus M V. Mechanisms of resistance to chimeric antigen receptor-T cells in haematological malignancies. Nat Rev Drug Discov 2023;22:976–95. 10.1038/s41573-023-00807-1.

[24] Dufva O, Koski J, Maliniemi P, Ianevski A, Klievink J, Leitner J, et al. Integrated drug profiling and CRISPR screening identify essential pathways for CAR T-cell cytotoxicity. Blood 2020;135:597–609. 10.1182/blood.2019002121.

[25] Murphy J. Natural Killer Cells: Future Role for Cancer Immunotherapy. International Journal of Pharmaceutical and Bio-Medical Science 2022;02:116–7. 10.47191/ijpbms/v2-i6-01.

[26] Martin-Iglesias S, Herrera L, Santos S, Vesga MÁ, Eguizabal C, Lanceros-Mendez S, et al. Analysis of the impact of handling and culture on the expansion and functionality of NK cells. Front Immunol 2023;14. 10.3389/fimmu.2023.1225549.

[27] Lanier LL. NK CELL RECEPTORS. Annu Rev Immunol 1998;16:359–93. 10.1146/annurev.immunol.16.1.359.

[28] Sivori S, Vacca P, Del Zotto G, Munari E, Mingari MC, Moretta L. Human NK cells: surface receptors, inhibitory checkpoints, and translational applications. Cell Mol Immunol 2019;16:430–41. 10.1038/s41423-019-0206-4.

[29] Mehta RS, Rezvani K. Chimeric Antigen Receptor Expressing Natural Killer Cells for the Immunotherapy of Cancer. Front Immunol 2018;9. 10.3389/fimmu.2018.00283.

[30] Freund-Brown J, Chirino L, Kambayashi T. Strategies to enhance NK cell function for the treatment of tumors and infections. Crit Rev Immunol 2018;38:105–30. 10.1615/CritRevImmunol.2018025248.

[31] Daher M, Rezvani K. Next generation natural killer cells for cancer immunotherapy: the promise of genetic engineering. Curr Opin Immunol 2018;51:146–53. 10.1016/j.coi.2018.03.013.

[32] Childs RW, Carlsten M. Therapeutic approaches to enhance natural killer cell cytotoxicity against cancer: the force awakens. Nat Rev Drug Discov 2015;14:487–98. 10.1038/nrd4506.

[33] Lamers-Kok N, Panella D, Georgoudaki A-M, Liu H, Özkazanc D, Kučerová L, et al. Natural killer cells in clinical development as non-engineered, engineered, and combination therapies. J Hematol Oncol 2022;15:164. 10.1186/s13045-022-01382-5.

[34] Tang X, Yang L, Li Z, Nalin AP, Dai H, Xu T, et al. First-in-man clinical trial of CAR NK-92 cells: safety test of CD33-CAR NK-92 cells in patients with relapsed and refractory acute myeloid leukemia. Am J Cancer Res 2018;8:1083–9.

[35] Parisi S, Ruggeri L, Dan E, Rizzi S, Sinigaglia B, Ocadlikova D, et al. Long-Term Outcome After Adoptive Immunotherapy With Natural Killer Cells: Alloreactive NK Cell Dose Still Matters. Front Immunol 2022;12. 10.3389/fimmu.2021.804988.

[36] Tong L, Jiménez-Cortegana C, Tay AHM, Wickström S, Galluzzi L, Lundqvist A. NK cells and solid tumors: therapeutic potential and persisting obstacles. Mol Cancer 2022;21:206. 10.1186/s12943-022-01672-z.

[37] Pasquini MC, Hu Z-H, Curran K, Laetsch T, Locke F, Rouce R, et al. Real-world evidence of tisagenlecleucel for pediatric acute lymphoblastic leukemia and non-Hodgkin lymphoma. Blood Adv 2020;4:5414–24. 10.1182/bloodadvances.2020003092.

[38] Riedell PA, Brower J, Nastoupil L, Perales M-A, Maziarz RT, McGuirk JP, et al. A Multicenter Analysis of Outcomes, Toxicities, and Patterns of Use with Commercial Axicabtagene Ciloleucel and Tisagenlecleucel for Relapsed/Refractory Aggressive B-Cell Lymphomas. Blood 2021;138:2512–2512. 10.1182/blood-2021-151971.

[39] Liu E, Marin D, Banerjee P, Macapinlac HA, Thompson P, Basar R, et al. Use of CAR-Transduced Natural Killer Cells in CD19-Positive Lymphoid Tumors. New England Journal of Medicine 2020;382:545–53. 10.1056/NEJMoa1910607.

[40] Liu E, Tong Y, Dotti G, Shaim H, Savoldo B, Mukherjee M, et al. Cord blood NK cells engineered to express IL-15 and a CD19-targeted CAR show long-term persistence and potent antitumor activity. Leukemia 2018;32:520–31. 10.1038/leu.2017.226.

[41] Marin D, Li Y, Basar R, Rafei H, Daher M, Dou J, et al. Safety, efficacy and determinants of response of allogeneic CD19-specific CAR-NK cells in CD19+ B cell tumors: a phase 1/2 trial. Nat Med 2024;30:772–84. 10.1038/s41591-023-02785-8.

[42] Bachanova V, Deol A, Al-Juhaishi TMS, Lulla PD, Byrne MT, Wong C, et al. Safety and Efficacy of FT522, a First-in-Class, Multi-Antigen Targeted, Off-the-Shelf, iPSC-Derived CD19 CAR NK Cell Therapy with Alloimmune Defense Receptor (ADR) in Relapsed/Refractory B-Cell Lymphoma. Blood 2024;144:6543–6543. 10.1182/blood-2024-198684.

[43] Ghobadi A, Bachanova V, Patel K, Park JH, Flinn I, Riedell PA, et al. Induced pluripotent stem-cell-derived CD19-directed chimeric antigen receptor natural killer cells in B-cell lymphoma: a phase 1, first-in-human trial. The Lancet 2025;405:127–36. 10.1016/S0140-6736(24)02462-0.

[44] Georgiou K, Chen L, Berglund M, Ren W, de Miranda NFCC, Lisboa S, et al. Genetic basis of PD-L1 overexpression in diffuse large B-cell lymphomas. Blood 2016;127:3026–34. 10.1182/blood-2015-12-686550.

[45] Menter T, Tzankov A. Mechanisms of Immune Evasion and Immune Modulation by Lymphoma Cells. Front Oncol 2018;8. 10.3389/fonc.2018.00054.

[46] Wise JF, Nakken S, Steen CB, Vodák D, Trøen G, Johannessen B, et al. Mutational dynamics and immune evasion in diffuse large B-cell lymphoma explored in a relapse-enriched patient series. Blood Adv 2020;4:1859–66. 10.1182/bloodadvances.2019001325.

[47] Fangazio M, Ladewig E, Gomez K, Garcia-Ibanez L, Kumar R, Teruya-Feldstein J, et al. Genetic mechanisms of HLA-I loss and immune escape in diffuse large B cell lymphoma. Proceedings of the National Academy of Sciences 2021;118. 10.1073/pnas.2104504118.

[48] Leveille E, Johnson NA. Genetic Events Inhibiting Apoptosis in Diffuse Large B Cell Lymphoma. Cancers (Basel) 2021;13:2167. 10.3390/cancers13092167.

[49] Zhong L, Li Y, Xiong L, Wang W, Wu M, Yuan T, et al. Small molecules in targeted cancer therapy: advances, challenges, and future perspectives. Signal Transduct Target Ther 2021;6:201. 10.1038/s41392-021-00572-w.

[50] Zhao X-Y, Wang X-Y, Wei Q-Y, Xu Y-M, Lau ATY. Potency and Selectivity of SMAC/DIABLO Mimetics in Solid Tumor Therapy. Cells 2020;9:1012. 10.3390/cells9041012.

[51] Wang S. Design of Small-Molecule Smac Mimetics as IAP Antagonists. Curr. Top. Microbiol. Immunol., vol. 348, Springer; 2010, p. 89–113. 10.1007/82_2010_111.

[52] Beug ST, Tang VA, LaCasse EC, Cheung HH, Beauregard CE, Brun J, et al. Smac mimetics and innate immune stimuli synergize to promote tumor death. Nat Biotechnol 2014;32:182–90. 10.1038/nbt.2806.

[53] Allensworth JL, Sauer SJ, Lyerly HK, Morse MA, Devi GR. Smac mimetic Birinapant induces apoptosis and enhances TRAIL potency in inflammatory breast cancer cells in an IAP-dependent and TNF-α-independent mechanism. Breast Cancer Res Treat 2013;137:359–71. 10.1007/s10549-012-2352-6.

[54] Benetatos CA, Mitsuuchi Y, Burns JM, Neiman EM, Condon SM, Yu G, et al. Birinapant (TL32711), a Bivalent SMAC Mimetic, Targets TRAF2-Associated cIAPs, Abrogates TNF-Induced NF-κB Activation, and Is Active in Patient-Derived Xenograft Models. Mol Cancer Ther 2014;13:867–79. 10.1158/1535-7163.MCT-13-0798.

[55] Fischer K, Tognarelli S, Roesler S, Boedicker C, Schubert R, Steinle A, et al. The Smac Mimetic BV6 Improves NK Cell-Mediated Killing of Rhabdomyosarcoma Cells by Simultaneously Targeting Tumor and Effector Cells. Front Immunol 2017;8. 10.3389/fimmu.2017.00202.

[56] Gurney M, Stikvoort A, Nolan E, Kirkham-McCarthy L, Khoruzhenko S, Shivakumar R, et al. CD38 knockout natural killer cells expressing an affinity optimized CD38 chimeric antigen receptor successfully target acute myeloid leukemia with reduced effector cell fratricide. Haematologica 2020;107:437–45. 10.3324/haematol.2020.271908.

[57] Kundu S, Durkan L, O’Dwyer M, Szegezdi E. Protocol for isolation and expansion of natural killer cells from human peripheral blood scalable for clinical applications. Biol Methods Protoc 2025;10. 10.1093/biomethods/bpaf015.

[58] Denman CJ, Senyukov V V., Somanchi SS, Phatarpekar P V., Kopp LM, Johnson JL, et al. Membrane-Bound IL-21 Promotes Sustained Ex Vivo Proliferation of Human Natural Killer Cells. PLoS One 2012;7:e30264. 10.1371/journal.pone.0030264.

[59] McCord R, Bolen CR, Koeppen H, Kadel EE, Oestergaard MZ, Nielsen T, et al. PD-L1 and tumor-associated macrophages in de novo DLBCL. Blood Adv 2019;3:531–40. 10.1182/bloodadvances.2018020602.

[60] Harris CR, Millman KJ, van der Walt SJ, Gommers R, Virtanen P, Cournapeau D, et al. Array programming with NumPy. Nature 2020;585:357–62. 10.1038/s41586-020-2649-2.

[61] Sekine K, Takubo K, Kikuchi R, Nishimoto M, Kitagawa M, Abe F, et al. Small Molecules Destabilize cIAP1 by Activating Auto-ubiquitylation. Journal of Biological Chemistry 2008;283:8961–8. 10.1074/jbc.M709525200.

[62] Prager I, Liesche C, van Ooijen H, Urlaub D, Verron Q, Sandström N, et al. NK cells switch from granzyme B to death receptor–mediated cytotoxicity during serial killing. Journal of Experimental Medicine 2019;216:2113–27. 10.1084/jem.20181454.

[63] Bhat R, Watzl C. Serial Killing of Tumor Cells by Human Natural Killer Cells – Enhancement by Therapeutic Antibodies. PLoS One 2007;2:e326. 10.1371/journal.pone.0000326.

[64] Cillessen SAGM, Meijer CJLM, Ossenkoppele GJ, Castricum KCM, Westra AH, Niesten P, et al. Human soluble TRAIL/Apo2L induces apoptosis in a subpopulation of chemotherapy refractory nodal diffuse large B-cell lymphomas, determined by a highly sensitive *in vitro* apoptosis assay. Br J Haematol 2006;134:283–93. 10.1111/j.1365-2141.2006.06186.x.

[65] Piechna K, Żołyniak A, Jabłońska E, Noyszewska-Kania M, Szydłowski M, Żerek B, et al. Activity and rational combinations of a novel, engineered chimeric, TRAIL-based ligand in diffuse large B-cell lymphoma. Front Oncol 2022;12. 10.3389/fonc.2022.1048741.

[66] Hussain AR, Uddin S, Bu R, Khan OS, Ahmed SO, Ahmed M, et al. Resveratrol Suppresses Constitutive Activation of AKT via Generation of ROS and Induces Apoptosis in Diffuse Large B Cell Lymphoma Cell Lines. PLoS One 2011;6:e24703. 10.1371/journal.pone.0024703.

[67] Shivapurkar N, Toyooka S, Toyooka KO, Reddy J, Miyajima K, Suzuki M, et al. Aberrant methylation of trail decoy receptor genes is frequent in multiple tumor types. Int J Cancer 2004;109:786–92. 10.1002/ijc.20041.

[68] Mouzakiti A, Packham G. Regulation of tumour necrosis factor-related apoptosis-inducing ligand (TRAIL)-induced apoptosis in Burkitt’s lymphoma cell lines. Br J Haematol 2003;122:61–9. 10.1046/j.1365-2141.2003.04424.x.

[69] Anees M, Horak P, Schiefer A-I, Vaňhara P, El-Gazzar A, Perco P, et al. The potential evasion of immune surveillance in mucosa associated lymphoid tissue lymphoma by DcR2-mediated up-regulation of nuclear factor-κB. Leuk Lymphoma 2015;56:1440–9. 10.3109/10428194.2014.953149.

[70] van der Sloot AM, Tur V, Szegezdi E, Mullally MM, Cool RH, Samali A, et al. Designed tumor necrosis factor-related apoptosis-inducing ligand variants initiating apoptosis exclusively via the DR5 receptor. Proceedings of the National Academy of Sciences 2006;103:8634–9. 10.1073/pnas.0510187103.

[71] Tur V, van der Sloot AM, Reis CR, Szegezdi E, Cool RH, Samali A, et al. DR4-selective Tumor Necrosis Factor-related Apoptosis-inducing Ligand (TRAIL) Variants Obtained by Structure-based Design. Journal of Biological Chemistry 2008;283:20560–8. 10.1074/jbc.M800457200.

[72] Lee YG, Guruprasad P, Ghilardi G, Pajarillo R, Sauter CT, Patel R, et al. Modulation of BCL-2 in Both T Cells and Tumor Cells to Enhance Chimeric Antigen Receptor T-cell Immunotherapy against Cancer. Cancer Discov 2022;12:2372–91. 10.1158/2159-8290.CD-21-1026.

[73] Anderson MA, Huang D, Roberts A. Targeting BCL2 for the Treatment of Lymphoid Malignancies. Semin Hematol 2014;51:219–27. 10.1053/j.seminhematol.2014.05.008.

[74] Lee DH, Kim GW, Kwon SH. The HDAC6-selective inhibitor is effective against non-Hodgkin lymphoma and synergizes with ibrutinib in follicular lymphoma. Mol Carcinog 2019;58:944–56. 10.1002/mc.22983.

[75] Klanova M, Klener P. BCL-2 Proteins in Pathogenesis and Therapy of B-Cell Non-Hodgkin Lymphomas. Cancers (Basel) 2020;12:938. 10.3390/cancers12040938.

[76] Li Y, Hermanson DL, Moriarity BS, Kaufman DS. Human iPSC-Derived Natural Killer Cells Engineered with Chimeric Antigen Receptors Enhance Anti-tumor Activity. Cell Stem Cell 2018;23:181–192.e5. 10.1016/j.stem.2018.06.002.

[77] Bai L, Smith DC, Wang S. Small-molecule SMAC mimetics as new cancer therapeutics. Pharmacol Ther 2014;144:82–95. 10.1016/j.pharmthera.2014.05.007.

[78] Gentle IE, Moelter I, Lechler N, Bambach S, Vucikuja S, Häcker G, et al. Inhibitors of apoptosis proteins (IAPs) are required for effective T-cell expansion/survival during antiviral immunity in mice. Blood 2014;123:659–68. 10.1182/blood-2013-01-479543.

[79] Welsh K, Milutinovic S, Ardecky RJ, Gonzalez-Lopez M, Ganji SR, Teriete P, et al. Characterization of Potent SMAC Mimetics that Sensitize Cancer Cells to TNF Family-Induced Apoptosis. PLoS One 2016;11:e0161952. 10.1371/journal.pone.0161952.

[80] Burton AM, Ligman BR, Kearney CA, Murray SE. SMAC mimetics inhibit human T cell proliferation and fail to augment type 1 cytokine responses. Cell Immunol 2023;384:104674. 10.1016/j.cellimm.2023.104674.

[81] Tchoghandjian A, Jennewein C, Eckhardt I, Momma S, Figarella-Branger D, Fulda S. Smac mimetic promotes glioblastoma cancer stem-like cell differentiation by activating NF-κB. Cell Death Differ 2014;21:735–47. 10.1038/cdd.2013.200.

[82] Kayagaki N, Yamaguchi N, Nakayama M, Takeda K, Akiba H, Tsutsui H, et al. Expression and Function of TNF-Related Apoptosis-Inducing Ligand on Murine Activated NK Cells. The Journal of Immunology 1999;163:1906–13. 10.4049/jimmunol.163.4.1906.

[83] Smyth MJ, Takeda K, Hayakawa Y, Peschon JJ, van den Brink MRM, Yagita H. Nature’s TRAIL—On a Path to Cancer Immunotherapy. Immunity 2003;18:1–6. 10.1016/S1074-7613(02)00502-2.

[84] Ong SY, Chen Y, Tan MSY, Ho AYL, Hwang WYK, Lim FLWI. Current perspectives on resistance to chimeric antigen receptor T-cell therapy and strategies to improve efficacy in B-cell lymphoma. Eur J Haematol 2024;112:144–52. 10.1111/ejh.13964.

[85] Montinaro A, Walczak H. Harnessing TRAIL-induced cell death for cancer therapy: a long walk with thrilling discoveries. Cell Death Differ 2023;30:237–49. 10.1038/s41418-022-01059-z.

[86] Naval J, de Miguel D, Gallego-Lleyda A, Anel A, Martinez-Lostao L. Importance of TRAIL Molecular Anatomy in Receptor Oligomerization and Signaling. Implications for Cancer Therapy. Cancers (Basel) 2019;11:444. 10.3390/cancers11040444.

[87] Yi F, Cohen T, Zimmerman N, Dündar F, Zumbo P, Eltilib R, et al. CAR-engineered lymphocyte persistence is governed by a FAS ligand–FAS autoregulatory circuit. Nat Cancer 2025;6:1638–55. 10.1038/s43018-025-01009-x.

[88] O’ Reilly E, Tirincsi A, Logue SE, Szegezdi E. The Janus Face of Death Receptor Signaling during Tumor Immunoediting. Front Immunol 2016;7. 10.3389/fimmu.2016.00446.

[89] Szegezdi E, Reis CR, Sloot AM van der, Natoni A, O’Reilly A, Reeve J, et al. Targeting AML through DR4 with a novel variant of rhTRAIL. J Cell Mol Med 2011;15:2216–31. 10.1111/j.1582-4934.2010.01211.x.

[90] Chesi M, Mirza NN, Garbitt VM, Sharik ME, Dueck AC, Asmann YW, et al. IAP antagonists induce anti-tumor immunity in multiple myeloma. Nat Med 2016;22:1411–20. 10.1038/nm.4229.

[91] Fichtner M, Bozkurt E, Salvucci M, McCann C, McAllister KA, Halang L, et al. Molecular subtype-specific responses of colon cancer cells to the SMAC mimetic Birinapant. Cell Death Dis 2020;11:1020. 10.1038/s41419-020-03232-z.

[92] Bariboloka KT, Serrano-Saenz S, Savcigil DP, Spöck S, Poss RE, Schreurs LD, et al. Expression of cFLIP in B cells is essential for diffuse large B-cell lymphoma pathogenesis. Blood 2026;148:1011–25. 10.1182/blood.2026033320.

[93] Kimman T, Slomp A, Martens A, Grabherr S, Li S, van Diest E, et al. Serpin B9 controls tumor cell killing by CAR T cells. J Immunother Cancer 2023;11:e006364. 10.1136/jitc-2022-006364.

[94] Brinkmann BJ, Capraz T, Roider T, Knoll M, Kolb C, Liu Y, et al. Proteomic profiling identifies Serpin B9 as mediator of resistance to CAR T-cell and bispecific antibody treatment in B-cell lymphoma 2023. 10.1101/2023.06.26.546507.

[95] Iyori M, Zhang T, Pantel H, Gagne BA, Sentman CL. TRAIL/DR5 Plays a Critical Role in NK Cell-Mediated Negative Regulation of Dendritic Cell Cross-Priming of T Cells. The Journal of Immunology 2011;187:3087–95. 10.4049/jimmunol.1003879.

[96] Majzner RG, Mackall CL. Tumor Antigen Escape from CAR T-cell Therapy. Cancer Discov 2018;8:1219–26. 10.1158/2159-8290.CD-18-0442.

[97] Jackson HJ, Brentjens RJ. Overcoming Antigen Escape with CAR T-cell Therapy. Cancer Discov 2015;5:1238–40. 10.1158/2159-8290.CD-15-1275.

[98] Feng Y, Liu X, Li X, Zhou Y, Song Z, Zhang J, et al. Novel BCMA-OR-CD38 tandem-dual chimeric antigen receptor T cells robustly control multiple myeloma. Oncoimmunology 2021;10. 10.1080/2162402X.2021.1959102.

[99] Lin MJ, Chorazeczewski JK, Pantsulaia G, Cooper A, Sohn M, Reci S, et al. Harnessing Fas–FasL–Dependent Bystander Killing to Mitigate Antigen Escape in CAR-T Therapy. Blood Cancer Discov 2026:OF1–21. 10.1158/2643-3230.BCD-26-0329.

